# Rare codons frame a translational rhythm at gene starts and between protein structural elements

**DOI:** 10.64898/2026.11.30.770248

**Authors:** James Heuschkel, Laura Kingsley, Noah Pefaur, Steven Cramer

## Abstract

Synonymous codon choice is thought to tune translation, both at the start of transcribed genes and, through co-translational folding, along the protein. However, most studies have focused on one or a few model organisms and have come to differing conclusions. Here we analyze more than 155 million coding sequences from over 38 thousand species, while controlling for gene position and base composition. We find that rare codons are enriched in the first 50 codons of genes across cellular life, except in fungi, supporting the classical idea of a translational ramp that spaces out ribosomes at the start of mRNA. Across eukaryotes, rare codons are more common in coils than in helices and strands. In jawed vertebrates, rare codons also mark the first residues of helices and strands. Rare codons thus cluster where translation begins and around the boundaries of secondary structure, consistent with a translational rhythm that aids co-translational folding.

## Introduction

Synonymous codons, despite coding for the same amino acid, have been demonstrated to yield significant differences in translational output^1^. Unsurprisingly, these synonymous codons are not used equally in genomes^2^. While evolutionary pressure acting to enhance translation efficiency may be a factor, this observation may also be partially explained by confounding functional variables, such as mutation and genetic drift^3^. Codon usage has been shown to closely match and co-evolve with tRNA abundance^4^, and comparative studies support a link between codon usage, tRNA availability and translational efficiency^5,6^. Various experimental studies have shown that rare codons physically slow down translation as the ribosome waits to recruit a less abundant tRNA^7–10^. We therefore use codon rarity as a proxy for slower translation. However, the placement of rare codons along coding sequences and relative to protein secondary structure remains heavily debated.

Codon choice varies with position along a gene and is purported to drive effects on gene expression and translational fidelity. The classic observation is that rare codons are enriched in the first 30 to 50 codons, which has been proposed to act as a translational ramp that spaces out ribosomes and limits collisions downstream^11^, supporting translational efficiency. The idea remains contested. A re-examination in yeast found that translated-gene starts are less evolutionarily conserved and proposed that rapid sequence turnover continually mutates 5′ coding regions. Because these regions have had less time for selection to optimize codon usage, they may retain more rare codons^12^. Another refuting argument proposes that 5’ rare codons have been selected for as they lead to weaker mRNA structure around the start codon, as rare codons are typically A/T ending which decreases structure^13,14^; weaker mRNA structure at the start of sequences has been shown to lead to higher protein expression, supporting the notion that evolutionary selection pushes for weaker mRNA structure^15^. While rare codon placement at the 5’ of genes and its potential origins are debated, the prevalence of this phenomenon has yet to be established across the tree of life, with almost all studies focusing on one, or a few, model organisms.

Rare codons are also theorized to be placed relative to protein secondary structure, as rare codons may pace the ribosome and give each structural element time to properly fold before moving onto the next^16^. Rare codons have been linked to coils (loops) and strands, rather than helices in *E. coli*^17^. Another study in *E. coli* found rare codons occur more frequently after domain boundaries within a protein^18^, other work in yeast broadly suggested that rare codons are placed relative to protein secondary structure and domain boundaries^19^. Contrasting work, across *E. coli*, yeast and humans, found no link between domain boundaries, but did see a higher frequency of rare codons at the start of secondary structure^20^. These studies reviewed elsewhere^21^, again focus on a small subset of species, and report differing associations between codon usage and protein structure.

In this work, we test these ideas together across more than 155 million coding sequences stemming from over 38 thousand species, giving us a unique perspective on codon usage across the entire tree of life. Within each species, we translate proteins using their respective genetic codes. We then define rare codons within each species and align the placement of these rare codons with a predicted secondary structure for each protein sequence. Additionally, we control various confounding variables which could pressure selection on codon usage, outside of selection for translational processes themself. Once controlled, we find that a 5’ rare codon ramp is present across the tree of life, outside of fungi. Beyond this, we find that eukaryotes tend to place rare codons within coils as opposed to helices and strands, supporting a hypothesis that a ribosome may be purposely slowed down in between protein secondary structure, allowing proper folding. Lastly and more specifically, we find that jawed vertebrates place rare codons at the start of secondary structure. These findings, across the widest dataset to date, provide a more defensible link between codon placement and co-translational folding.

## Results

### A coding-sequence resource spanning cellular life

To compare rare codon placement with protein structure, we collected one NCBI RefSeq assembly per species across nine organismal groups^22^. We translated each coding sequence using the genetic code listed in NCBI, which can differ between species, such as bacteria who have alternative start codons. This yielded 155,049,696 coding sequences from 38,390 species.

**Fig. 1:**
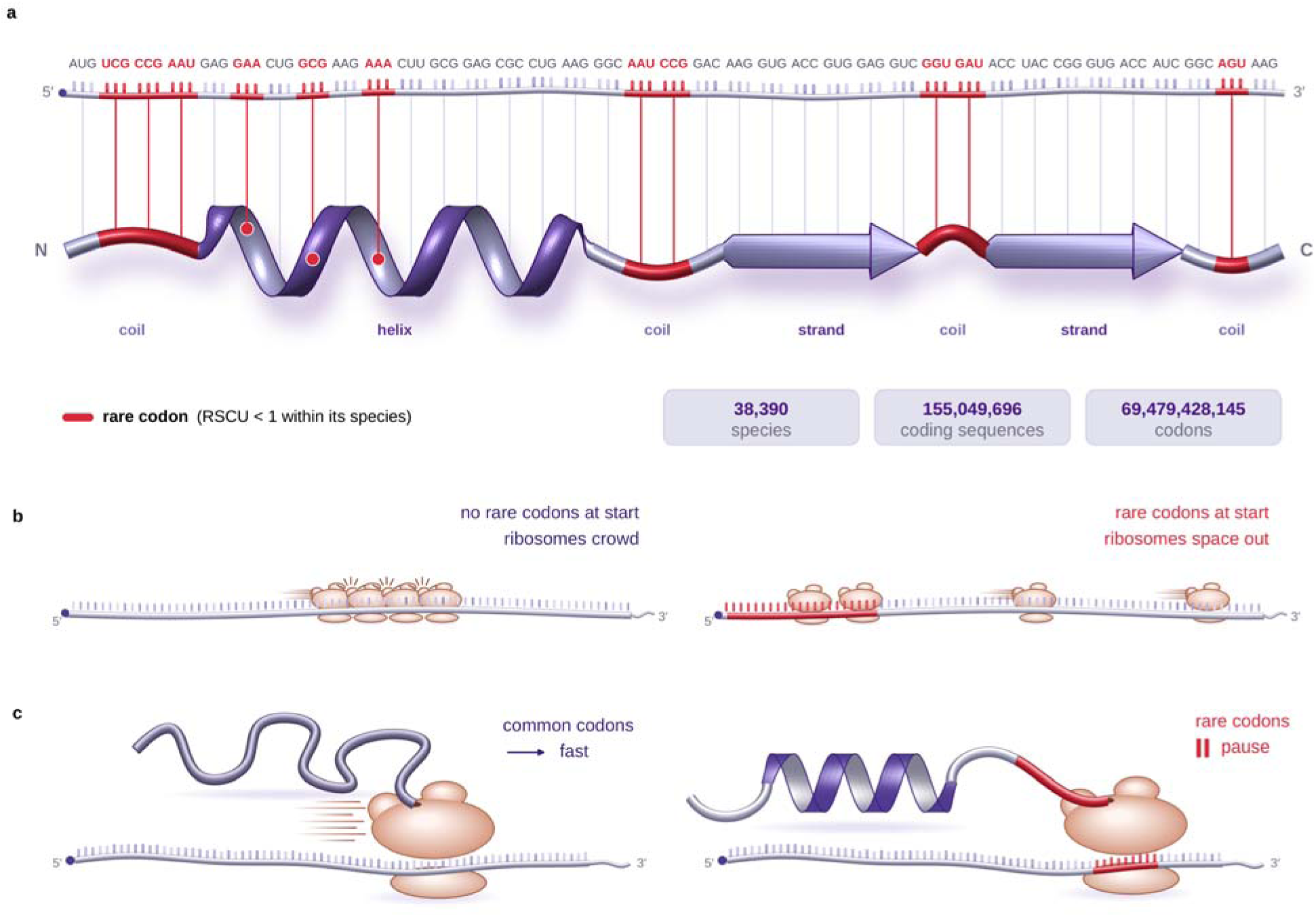
Linking codon usage to protein structure across cellular life. (a) We analyzed 155,049,696 coding sequences from 38,390 species. Rare codons were defined from within-species codon usage (RSCU < 1; red) and mapped onto S4PRED-predicted protein secondary structure, pairing each codon with the structural context of its encoded residue. (b) Proposed translational-ramp model in which rare codons at gene starts slow early elongation, spacing out ribosomes and limiting downstream collisions. (c) Proposed co-translational folding model in which slower translation at rare codons gives the growing protein more time to fold between secondary structural elements.

We then predicted the secondary structure of each protein with S4PRED^23^, labeling every residue as a helix, strand or coil (loop) (**Methods**). Within each species, a codon was defined as rare if it is used less often than expected under uniform synonymous usage (RSCU < 1). Because rarity is defined within each species, every statistical test was performed intra-species before comparing across groups. This leaves every residue paired with both its predicted structure and the rarity of its codon (**Fig. 1a**). We then set out to answer whether rare codons are enriched at gene starts, consistent with a proposed role in spacing out ribosomes (**Fig. 1b**); additionally, we asked whether rare codons were positioned relative to protein secondary structure, to test the hypothesis that rare codons are used to slow translation and assist with proper protein folding (**Fig. 1c**). We are also making this dataset available for broader use, including for training codon language models^24–26^.

### The 5’ rare codon ramp is present across cellular life

We first asked whether rare codons are enriched at the 5’ of transcribed genes. This pattern has been reported in several model organisms and has been suggested to pace ribosomes as they translate along an mRNA, but how widespread it is, and why it exists, is still debated^11–14^. In this work, we report odds ratios (OR), where values above 1 mean rare codons are more common in the region being tested, and values below 1 mean they are less common.

Rare codons were enriched in the first 50 codons of genes in nearly every group (**Fig. 2b**). Bacteria showed the strongest translational ramp (OR 1.29 across the first 50 codons and 1.87 across the first ten), which faded further into the gene (**Fig. 2a**). The ramp was present in 93% of bacterial species and 92% of archaeal species, held when each NCBI taxonomic family was counted only once (**Fig. 2c**), and was seen across all gene lengths (**Supplementary Fig. 1**). A weaker enrichment was also seen in the last 50 codons of most groups (**Fig. 2a**).

**Fig. 2:**
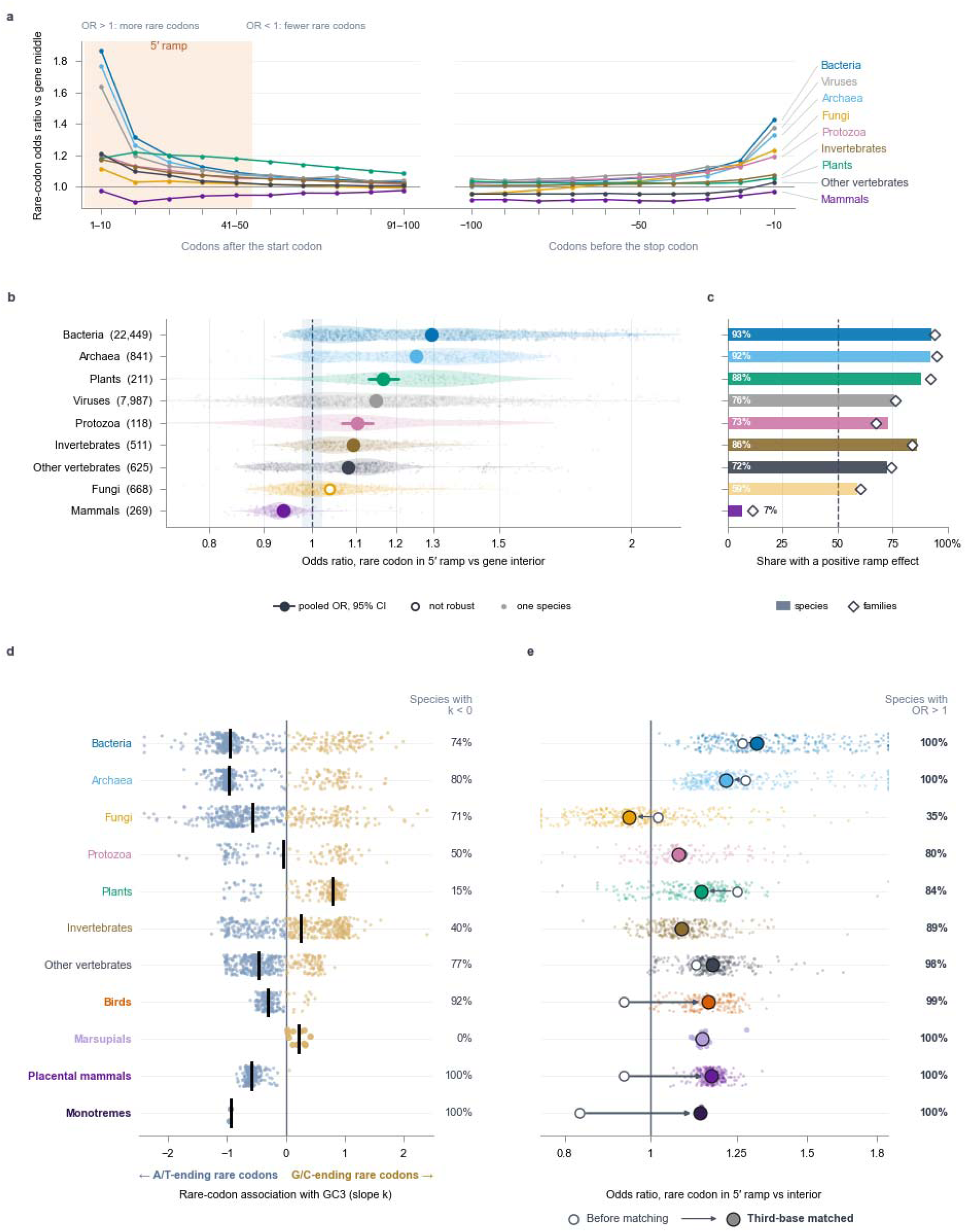
The 5′ rare-codon ramp is widespread across cellular life after accounting for third-base composition. (a) Rare-codon odds ratios across 10-codon windows spanning the first and last 100 codons of genes, relative to the gene middle. The first 50 codons define the 5′ ramp. (b) Pooled odds ratios for rare codons in the 5′ ramp relative to the gene interior across organism groups. Points show species, filled circles show robust pooled estimates and open circles indicate effects that were not robust. (c) Percentage of species and NCBI families showing a positive 5′ ramp, with each family counted once. (d) Association between each species’ rare-codon and GC3 profiles. Negative k indicates predominantly A/T-ending rare codons and positive k predominantly G/C-ending rare codons; percentages give the proportion of species with k < 0. (e) Effect of matching rare and common synonymous codons by third-base composition. Open circles show median ramp effects before matching and filled circles after matching; percentages give the proportion of species with a matched odds ratio above 1.

Mammals and a subset of other vertebrates, birds, were notable exceptions, with fewer rare codons at gene starts than in the rest of the gene (**Fig. 2b**). Unlike the rest of mammals (249 of 256), which seemed not to have a 5’ rare codon ramp, all 12 marsupials did (**Supplementary Fig. 2**). We set out to examine what kept marsupials from fitting in with the rest of the mammals, as well as the rest of the outliers.

Synonymous codons mostly differ at their third base, and in birds and mammals, gene starts are rich in G/C-ending codons, a trait known to be under evolutionary pressure^27–31^ (**Supplementary Fig. 3a,b**). Additionally, CpG ending codons were upregulated at the 5’ of genes in vertebrates (**Supplementary Fig. 4).** If a species’ rare codons mostly end in A/T, a GC-rich gene start will hold fewer of them, hiding the ramp. As can be seen in **Figure 2d**., all placental mammals, 92% of birds and both monotremes have mostly A/T-ending rare codons, meanwhile all 12 marsupials have mostly G/C-ending rare codons, explaining why they appeared to keep the translational ramp.

To remove this effect, we compared each rare codon only with common synonymous codons sharing its third base class. For instance, GCA is compared only with GCT, and GCG only with GCC. Once controlled, the 5’ ramp appeared in every group except fungi (**Fig. 2e**), and the reversal in placental mammals, birds and monotremes disappeared.

### Eukaryotes place rare codons in coils

We next asked whether rare codons are placed relative to secondary structure on the protein they code for. After controlling for third-base composition and excluding the first and last 50 codons of each gene, eukaryotes placed rare codons in coils more often than in helices or strands (**Fig. 3a**). This was most consistent in fungi and mammals, where nearly every species agreed, and was also seen in protozoa and other vertebrates. Prokaryotes and plants did not follow this pattern, with rare codons slightly favoring helices in bacteria and archaea, and strands in plants.

**Fig. 3:**
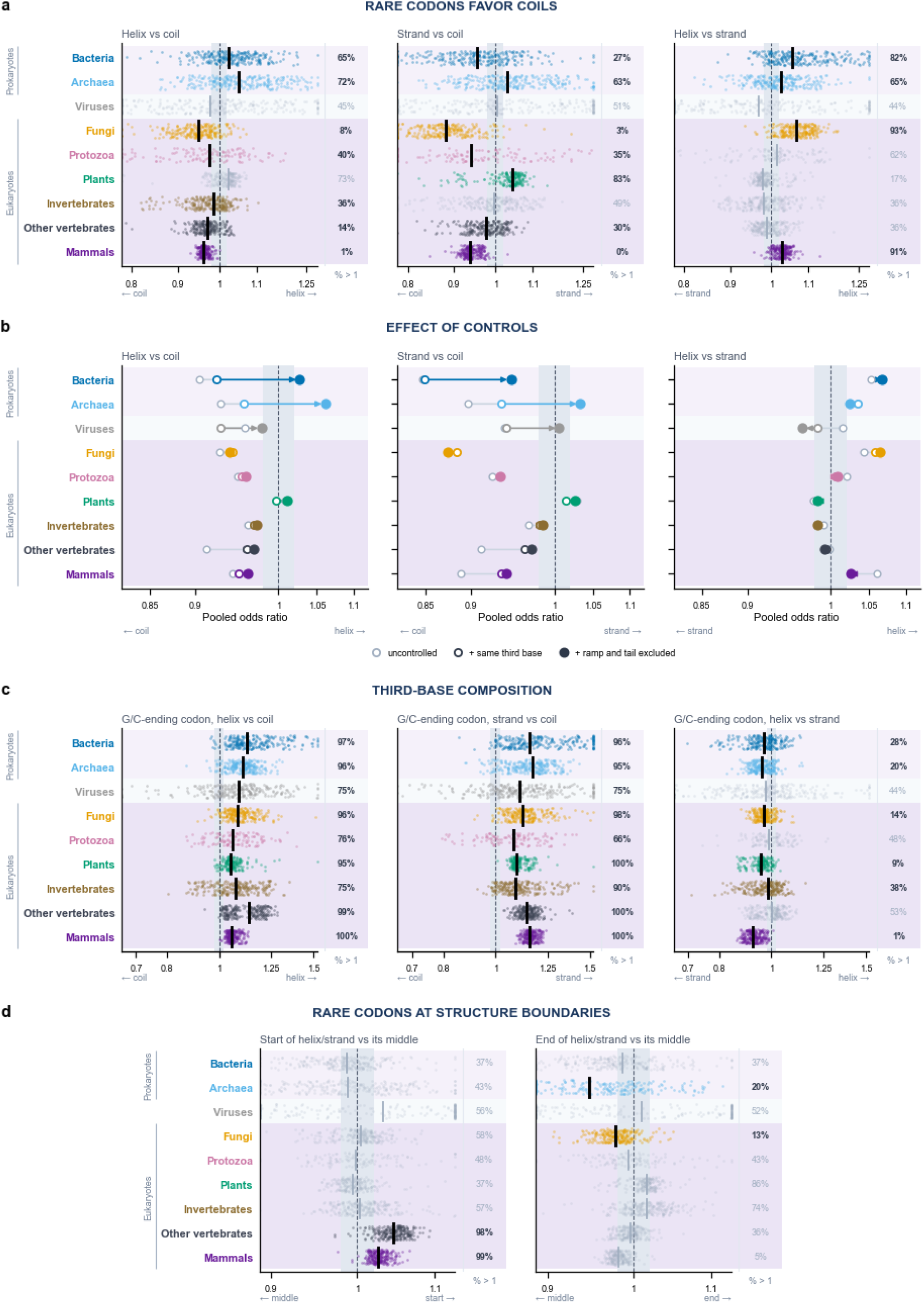
Rare codons preferentially occur in coils across eukaryotes and at structural starts in vertebrates. (a) Fully controlled odds ratios comparing rare-codon placement among coils, helices and strands. Rare codons were compared only with synonymous codons sharing their third-base class, and the first and last 50 codons of each gene were excluded. Points show species, bars show group medians, and percentages indicate the proportion of species with an odds ratio above 1. (b) Pooled odds ratios as controls are introduced sequentially: no controls, matching by third-base class, and additionally excluding the first and last 50 codons. (c) Odds ratios for G/C-ending versus A/T-ending codons across secondary structures, showing the compositional bias addressed by third-base matching. (d) Fully controlled odds ratios for rare codons in the first or last three residues of helices and strands relative to their middles. Groups without a robust effect are shown in grey.

Without controls, this picture changes (**Fig. 3b**). Rare codons appeared depleted from both helices and strands in every group except plants, prokaryotes included (**Supplementary Fig. 5**). First, G/C-ending codons, rare or not, are enriched in helices and strands across all groups (**Fig. 3c**). A species with mostly A/T-ending rare codons will therefore appear to avoid rare codons in helices and strands, and this apparent avoidance closely tracked each species’ rare codon composition (**Supplementary Fig. 6**). Comparing only codons that share a third base removes this effect.

Second, the starts of genes are coil rich. To keep the rare codon usage of the 5’ translational ramp from looking like a coil preference, we excluded the first and last 50 codons of each gene. With this control, the coil preference of rare codons in prokaryotes disappeared, indicating that it stemmed from gene position rather than structure (**Fig. 3b**). As a negative control, randomly shuffling which synonymous codons were labeled rare erased every structural and positional effect (**Supplementary Fig. 8**).

### Rare codons mark the starts of helices and strands in jawed vertebrates

A particularly striking pattern emerged at the starts of helices and strands. Once controlled, nearly every species of mammals and other vertebrates placed rare codons in the first three residues of helices and strands, as compared to the middle. In contrast, this was not observed with any other organismal groups (**Fig. 3d**). Interestingly, across the tree of life, this behavior was limited to jawed vertebrates (**Fig. 4a**). It held in 99% of 882 jawed vertebrate species and 133 of 134 orders, spanning sharks and rays, ray-finned fish, amphibians, reptiles, birds, marsupials and placental mammals (**Fig. 4b**; **Supplementary Fig. 9a**). However, this was not observed in any of the six lampreys and hagfish (non-jawed vertebrates) that we sampled.

**Fig. 4:**
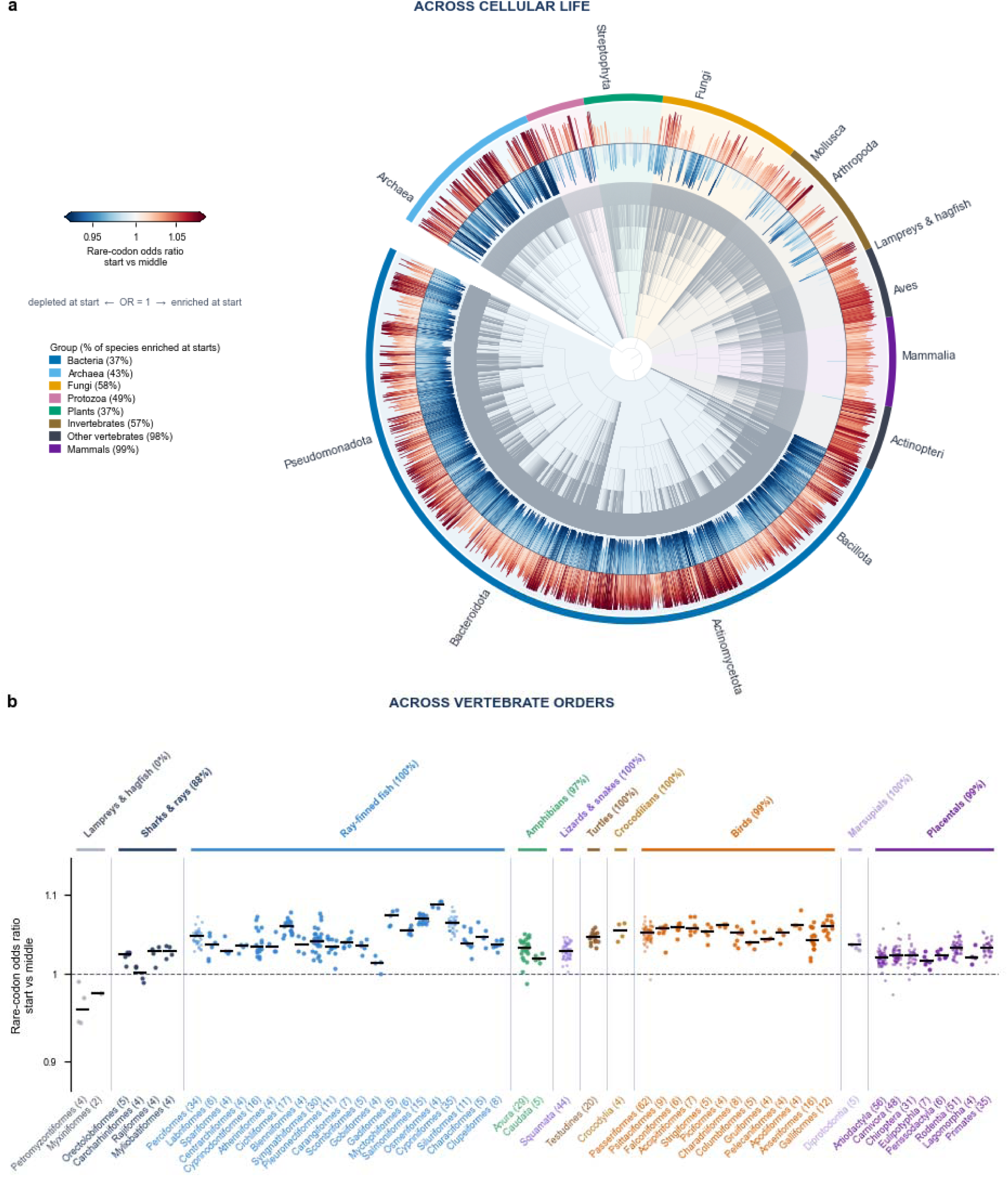
Rare codons mark the starts of secondary structures across jawed vertebrates. All estimates are controlled for third-base composition and gene position as described in Fig. 3. (a) Rare-codon enrichment at the first three residues of helices and strands relative to their middles across 25,643 cellular species, arranged by NCBI taxonomy. Red bars indicate enrichment at structure starts and blue bars indicate depletion; bar length reflects effect size. (b) The same effect across vertebrate orders, arranged in evolutionary order. Points represent species, horizontal bars indicate order medians, and percentages show the proportion of species with an odds ratio above 1. Jawed vertebrates consistently show enrichment at structure starts, whereas the sampled lamprey and hagfish species do not.

The ends of secondary structure behaved differently. Birds, marsupials and placental mammals, as well as archaea and fungi, avoided rare codons in the last three residues of helices and strands, while other vertebrates did not (**Supplementary Fig. 9b**). As stated above, jawed vertebrates place rare codons where secondary structure begins, and birds and mammals also avoid them at the end of secondary structures.

With billions of codons, even negligible effects can become statistically significant. We therefore treated species, rather than individual codons, as the unit of inference and required robust effects to be significant across species, exceed a minimum effect size, and point in the same direction in most species. After accounting for third-base composition, and for gene position in the protein structural analyses, three broad patterns remained (**Fig. 5**): the 5′ rare-codon ramp across cellular life, enrichment of rare codons in coils across eukaryotes, and enrichment of rare codons at the starts of helices and strands in jawed vertebrates.

**Fig. 5:**
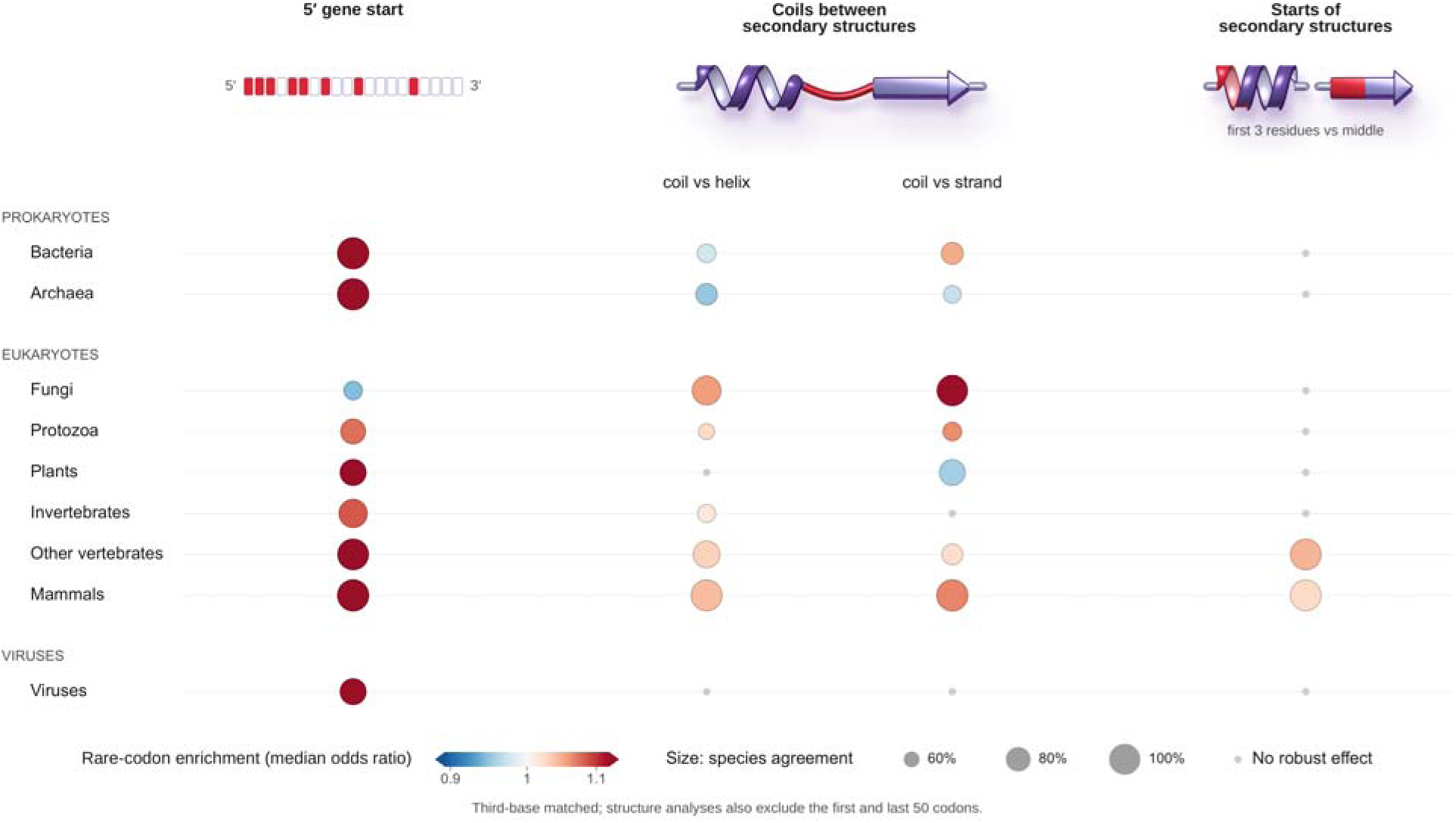
Summary of rare-codon placement after controlling for confounding effects. The three major patterns are shown across organism groups: enrichment of rare codons within the first 50 codons of genes, enrichment of rare codons in coils relative to helices and strands, and enrichment of rare codons within the first three residues of helices and strands relative to their middles. Color shows the median odds ratio across species, and circle size shows the proportion of species agreeing with the direction of the effect; small grey points indicate groups without a robust effect. The 5′ ramp is controlled for third-base composition, while structural analyses additionally exclude the first and last 50 codons of each gene.

## Discussion

Through the analysis of over 155 million sequences from more than 38 thousand species, we identified conserved positional patterns of rare codon usage relative to position within the transcribed gene, as well as to protein secondary structure. While prior work has explored these ideas, most have focused on one or a few model organisms, yielding limited statistical power in their conclusions.

We demonstrate that the placement of rare codons at the 5’ of sequences is conserved across the tree of life, apart from fungi. Additionally, in eukaryotes, rare codons are more likely to be placed within coils (loops), than in strands and helices. Lastly and more specifically, we find that jawed vertebrates are more likely to place rare codons at the start of protein secondary structure. Collectively, these findings support the idea that rare codon placement fine tunes the progression of a ribosome across a mRNA sequence, slowing down elongation where necessary for more efficient protein folding and production.

Our finding that the 5’ rare codon ramp is nearly universal across the tree of life directly supports earlier theories that these codons are being used to pace translation and space out ribosomes at the start of mRNA, preventing downstream collisions^32^ and yielding more efficient translation^11^. This finding has been recently contested, being defined as a “spandrel” or more simply put, a by-product of higher rates of mutation (sequence turnover) at the 5’ of sequences. This turnover leaves less time for evolution to select against the rare codons that result from such mutations^12^. Our findings argue against this idea for most of life. The ramp appears in 93% of bacterial species and 92% of archaeal species, and it holds when each family is counted only once, so a few heavily sampled groups do not drive it. It is unlikely that a by-product of mutation would land in the same place in so many unrelated lineages. Fungi are the exception, and their lack of a clear ramp fits the yeast study. We did not measure sequence turnover directly, so it may still play a role in some lineages.

We also pre-empt the argument that the 5’ of genes are under selective pressure to lower mRNA structure^13,14^. This selection may favor A/T ending codons which tend to decrease mRNA structure, those of which also tend to be rare. Our study accounts for this by comparing only synonymous codons that share the same third base composition. For instance, CCC is compared only with CCG, rather than CCA or CCT. This allows us to examine rare codon placement independently of differences in third-base GC content, thereby controlling for evolutionary pressures on both mRNA structure^13,14^ and GC content itself at gene starts^27,28,33^. After this control, the 5′ ramp was still present in every group except fungi, so the ramp is not just a side effect of A/T-ending codons at gene starts.

The preference to place rare codons within the coils of eukaryotic proteins speaks most directly to co-translational folding. The finding makes sense; rare codons cause ribosomes to slow down elongation, and by slowing down in loops in between secondary structure^7–9^, the prior structural element is given time to properly fold before moving onto the next. Wet-lab experiments support this model, showing that synonymous substitutions can alter elongation kinetics and affect protein folding^9,34–36^, while structural studies have demonstrated that protein secondary structure does begin forming before translation is complete^37^. We controlled two things that could make coils look rich in rare codons. First, G/C ending codons are enriched in helices and strands as opposed to coils, so we only compare synonymous codons sharing a third base, as discussed previously. Additionally, we do not consider the first and last 50 codons of each gene, which contain a disproportionate ratio of coils, especially in bacteria. This would otherwise make coils look rich in rare codons because of the 5′ rare codon ramp. We also find that jawed vertebrates are more likely to contain rare codons in the first few residues of secondary structure, which agrees with earlier reports that translation slows down as the ribosome first enters secondary structure^20^. This held up in 133 of 134 jawed vertebrate orders, but none of the lampreys, hagfish or other life that we sample, which places this feature’s origin after jawed vertebrates split from jawless fish roughly 500 million years ago^38^.

We speculate eukaryotes, except for plants, may differ from prokaryotes for several reasons. First, bacterial and archaeal proteins are smaller, have fewer domains, and have less intrinsic disorder than eukaryotic proteins^39^. Rare codons within the linkers between domains may lead to better co-translational folding, and rare codon placement between domains has been found and discussed before^18,19^. Additionally, prokaryotes couple transcription and translation where a ribosome trails RNA polymerase^40^, meaning polymerase pausing can shape ribosome pacing in ways that don’t depend on codons. Lastly, internal Shine-Dalgarno sequences can cause various pauses in bacterial translation and contribute to codon choice^41^. Plants remain an exception to this pattern, which may be an artifact of some extreme evolutionary pressures towards higher G/C content in their genomes^42^.

Several next steps could build on this work. We labeled each residue as a helix, strand or coil using a single-sequence predictor^23^. Predicted 3D structures would add detail on tertiary contacts and domain boundaries that these three labels cannot capture. We also used rare codons as a stand-in for slow translation. Measures weighted by tRNA abundance, along with ribosome profiling, could test directly whether the patterns we found reflect slower elongation.

In conclusion, these findings demonstrate that rare codons are placed with purpose. We find that rare codons are placed at the 5’ of genes in nearly all cellular life, supporting past hypotheses that rare codons help to space out ribosomes at the start of mRNA and prevent downstream collisions, promoting efficient translation. Next, nearly all eukaryotes place rare codons in between secondary structures, likely slowing translation and allowing the prior structural element time to properly fold. Lastly, we find that jawed vertebrates seem to have evolved to place rare codons at the start of secondary structure, once again supporting an idea of ribosomal pacing relative to secondary structure. The breadth of this dataset gives us the statistical power to show that rare codons help set the translational rhythm of the cell.

## Methods

### Coding sequence dataset

Coding sequences were collected from the NCBI RefSeq genomes FTP site^43^ for nine organism groups: archaea, bacteria, fungi, invertebrates, plants, protozoa, mammals, non-mammalian vertebrates and viruses. One assembly was kept per species, preferring the RefSeq reference assembly and otherwise the most recent assembly version. For each assembly we downloaded the nucleotide coding sequences, NCBI’s translated coding sequences and the assembly report, and joined each protein to its coding sequence by record identifier.

Genetic codes were retrieved for each taxon through NCBI E-utilities^44^, including both the nuclear and mitochondrial code. Each record was then assigned a translation table^45^: mitochondrial sequences used the taxon’s mitochondrial code, plastid, chloroplast and apicoplast sequences used table 11, and all other sequences used the nuclear code. When the taxonomy lookup failed (70 species), the record’s own transl_table annotation was used, and otherwise table 1. Organelle-encoded records were a small minority (5,674 mitochondrial, 9,481 plastid or chloroplast, 462 apicoplast and 1,196 nucleomorph), and the use of each genetic code is given in **Table 2**.

A coding sequence was kept only if its length was a multiple of three, it began with a valid start codon and ended with a valid stop codon for its translation table (including alternative start codons), it contained only A, C, G and T, and it had no internal in-frame stop. Exact duplicate sequences within a species were removed (11,044,503 in total). The final dataset contains 155,049,696 coding sequences from 38,390 species (**Table 1**).

**Table 1:** Dataset composition by organism group.

| Group | Species | Coding sequences | Codons |
|---|---|---|---|
| Bacteria | 22,449 | 90,915,344 | 29,685,200,096 |
| Viruses | 12,698 | 621,867 | 148,978,723 |
| Archaea | 841 | 2,562,057 | 738,702,502 |
| Fungi | 668 | 6,746,518 | 3,185,153,954 |
| Invertebrates | 511 | 11,481,524 | 7,561,939,732 |
| Non-mammalian vertebrates | 625 | 22,213,989 | 16,116,582,841 |
| Mammals | 269 | 11,037,162 | 7,622,043,827 |
| Plants | 211 | 8,337,865 | 3,817,986,794 |
| Protozoa | 118 | 1,133,370 | 592,839,676 |

**Table 2:** Coding sequence records assigned to each NCBI translation table. Counts were recorded at table assignment and may include records removed by later filtering.

| Table | Genetic code | Records |
|---|---|---|
| 11 | Bacterial, archaeal and plant plastid | 94.0 million |
| 1 | Standard | 60.8 million |
| 12 | Alternative yeast nuclear | 213,108 |
| 4 | Mold, protozoan and coelenterate mitochondrial; Mycoplasma | 152,188 |
| 6 | Ciliate nuclear | 80,252 |
| 2 | Vertebrate mitochondrial | 2,777 |
| 5 | Invertebrate mitochondrial | 1,364 |
| 3, 9, 13, 15, 16, 25 | Other | Trace |

### Secondary structure prediction

Three-state secondary structure^46^ (helix, strand or coil) was predicted for every protein with S4PRED^23^, using the published five-model ensemble. Proteins shorter than 30 or longer than 10,000 residues, or with more than 2% non-canonical residues, were excluded. Remaining non-canonical residues were replaced with their nearest canonical equivalent (for example, selenocysteine with cysteine). Each unique protein sequence was predicted once and the result was mapped back to every record carrying it.

To run S4PRED at this scale, proteins of different lengths were predicted together in batches. Because S4PRED is built from bidirectional recurrent layers^47^, simple padding would let the reverse pass begin on padding and corrupt the N-terminus of shorter proteins. We therefore packed each batch before the recurrent layers and discarded padded positions afterwards, leaving the published model and weights unchanged. Before use, this batched version had to reach at least 98% per-residue agreement with the original one-protein-at-a-time implementation on 300 randomly drawn proteins run in mixed-length batches. For each residue we kept the predicted class and its probability *p_max_*, and treated *p_max_* ≥ 0.80 as high confidence and *p_max_* ≤ 0.80 as low confidence (**Supplementary Fig. 5**). This value is confidence in the predicted class, not a prediction of intrinsic disorder.

### Codon rarity

For each species, only records using its dominant genetic code (the code assigned to most of its records) were analyzed. Codons whose meaning differs from the standard code, such as the TAA and TAG codons read as glutamine in ciliates^48,49^, were excluded, because they are extremely rare yet not placed at random and would otherwise dominate any rare-versus-common comparison. Records whose codon sequence disagreed with their translation were discarded.

For codon *c* encoding amino acid *a* in species *s*, relative synonymous codon usage (RSCU)^50^ was computed as

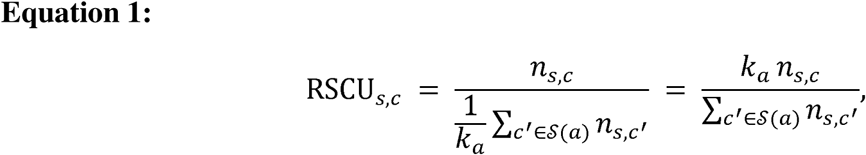

Where *n_s,c_* is the number of times *c* occurs, *S*(*a*) is the set of codons for *a* under that species’ genetic code, and *k_a_* is the number of those codons observed in the species. A codon was labeled rare if RSCU*_s,c_* < 1, meaning it is used less often than it would be if all synonymous codons were used equally. Rarity was therefore defined separately within each species. Amino acid families with fewer than 100 observed codons in a species were not used.

### Positional and structural annotation

Each codon was labeled with the predicted structure of its residue and its position within that helix or strand: the first three residues as the start, the last three as the end, and the remainder as the middle. For elements shorter than seven residues, the start and end windows were shortened to half the element length (rounded down) so that they did not overlap, and single-residue elements were excluded. Each codon was also assigned to the 5′ ramp (the first 50 codons^11,51^), the 3′ tail (the last 50 codons) or the gene interior, using only genes long enough that the ramp and tail do not overlap. For finer profiles, codons were also assigned to 10-codon windows across the first and last 100 codons, to tenths of the gene, and to one of four protein length classes (fewer than 200, 200–399, 400–799 and at least 800 codons). Codon counts were tallied per species, and every test below was computed from these counts.

### Statistical analysis

Because rarity is defined within each species, the species was the unit of inference. For each comparison (for example, the 5′ ramp against the gene interior, or helices against coils), we built a two-by-two table of rare and non-rare codons at the test and reference levels within each species, with one table, or stratum, per amino acid so that codons were only ever compared with their synonyms. A stratum was used only if it had at least 20 codons at each level, and a test was reported only if at least five species contributed. For stratum *i*, with *a_i_* rare and *c_i_* non-rare codons at the test level, *b_i_* rare and *d_i_* non-rare codons at the reference level, and *n_i_* codons in total, the strata were combined into a Mantel-Haenszel odds ratio^52^,

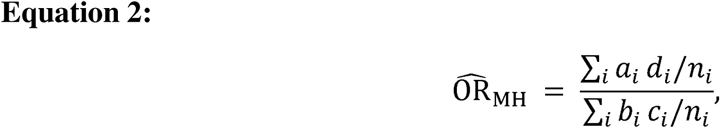

giving the per-species effect 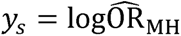. Its variance was estimated by the Robins-Breslow-Greenland method^53^,

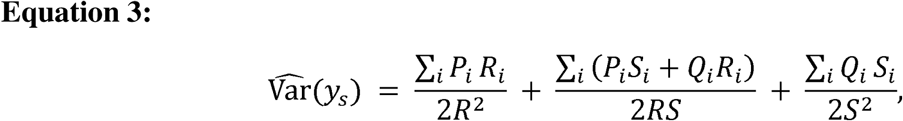

where 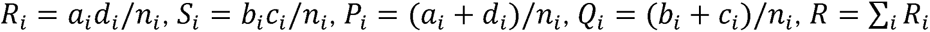. and 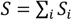 If either sum in Equation 2 was zero, the inverse-variance-weighted mean of the stratum log odds ratios, after adding 0.5 to every cell, was used instead^54^.

Per-species estimates were combined within each organism group by DerSimonian-Laird random-effects meta-analysis^55^. With *m* species, within-species variances *v_s_* and weights w_s_ = 1/v_s_, the variance between species was estimated from Cochran’s *Q*^56^ as

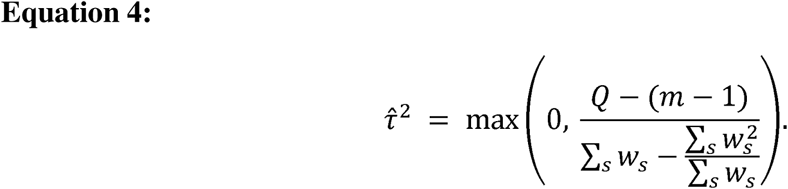

and the pooled log odds ratio and its standard error, using weights 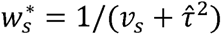, as

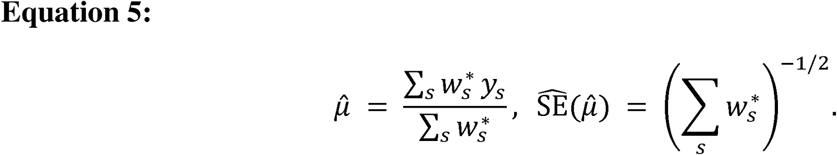

The primary test was a two-sided Wilcoxon signed-rank test^57^ on the per-species log odds ratios, supported by an exact sign test on the share of species pointing the same way and a 2,000-replicate bootstrap^58^ interval on the median. When fewer than six species contributed, the sign test was used as the primary test. A codon-level Cochran-Mantel-Haenszel test was computed only for comparison, since with roughly 10^10^ codons it is significant for almost any effect (**Supplementary Fig. 10c,d**).

For the same reason, a test against zero effect is not informative here, so we also tested against a smallest effect of interest^59^ of *δ* = 0.02 on the natural log odds scale, about a 2% change in odds,

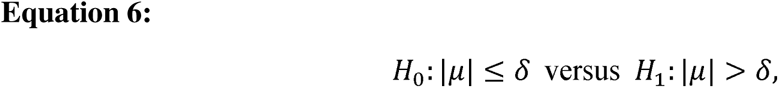

using the one-sided statistic 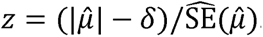. P-values were corrected for multiple testing by the Benjamini-Hochberg procedure^60^ within each family of hypotheses. A result was called robust only if it was significant after correction, exceeded the minimum effect, and pointed in the same direction in more than 60% of species.

### Controls for confounding

*Third-base composition.* Synonymous codons mostly differ at their third base, and G/C-ending codons are spread unevenly both along genes and among structural states. A shift in third-position GC content (GC3) can therefore look like a shift in rare-codon use. To remove this, each amino acid stratum was split by third-base class 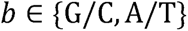, so that each rare codon was compared only with common synonymous codons sharing its third-base class (for alanine, GCA with GCT and GCG with GCC):

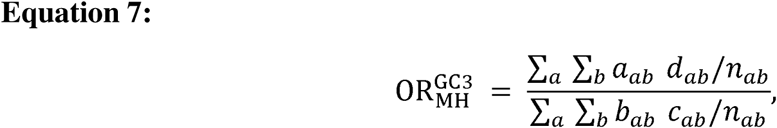

where the cell counts are defined as in Equation 2 but restricted to codons of amino acid *a* whose third base falls in class *b*. Rarity labels were not redefined. Two-codon families whose codons differ only in third-base class (Phe, Tyr, His, Gln, Asn, Lys, Asp, Glu and Cys) leave nothing to compare within a class and drop out through the minimum cell count, so this test is driven by the three-, four- and six-codon families. To measure the composition shift itself, the same tests were also run with the third base (G/C versus A/T) as the outcome in place of rarity, giving a GC3 odds ratio for each comparison (**Fig. 3c**; **Supplementary Figs. 3 and 6**). Structural comparisons were additionally repeated within G/C-ending and A/T-ending codons separately (**Supplementary Fig. 7**).

*Gene position.* Because gene starts are rich in coils, every structural comparison was repeated excluding the first and last 50 codons of each gene, so that the 5′ ramp could not appear as a structural preference. Estimates described as fully controlled (**Figs. 3a,d, 4 and 5**; **Supplementary Fig. 9**) apply both third-base matching and this exclusion. Excluding gene ends does not apply to the 5′ ramp itself, which is controlled for the third base only.

*Negative control.* Rarity labels were shuffled among the synonymous codons of each species, genetic code and amino acid, keeping the same number of rare codons per family and leaving all positional and structural counts unchanged. The 5′ ramp and helix versus coil comparisons were rerun across 20 shuffled replicates (**Supplementary Fig. 8**).

### Rare-codon composition (slope k)

To ask whether a species’ rare codons mostly end in A/T or in G/C, we compared its rare-codon and GC3 profiles along the gene. Let *x_s,w_* be the GC3 log odds ratio and *y_s,w_* the rare-codon log odds ratio (rare codons against all synonymous codons) of species *s* in 10-codon window *w*, each relative to the gene middle. The slope through the origin is

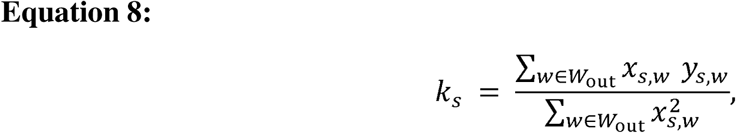

where *W_out_* is the set of 15 windows outside the 5′ ramp (codons 51 to 100 and the last 100 codons), so the ramp itself cannot set the slope. No intercept is fitted because both profiles are zero when there is no positional effect. A negative *k_s_* means windows with more G/C-ending codons hold fewer rare codons, so the species’ rare codons are mostly A/T-ending; a positive *k_s_* means they are mostly G/C-ending. Species with fewer than 10 of the 15 windows available were excluded. In **Supplementary Fig. 3a**, agreement between the two profiles is also summarized as the Pearson correlation across all 20 windows within each species.

### Taxonomic placement

Species were placed in the NCBI Taxonomy^45^ using the taxonomic identifier in each assembly report and the taxonomy release of 23 September 2026, with merged identifiers remapped to their current node. Species whose identifier could not be resolved were left out of analyses that require taxonomy, which is why species totals differ slightly between figures. Of 33,655 species with a 5′ ramp estimate, 33,592 were placed, of which 25,643 were cellular and 7,949 viral. Viruses (taxid 10239) were excluded from all taxonomic analyses, because virus taxonomy is not comparable in depth to that of cellular life. Lineages were summarized at the seven canonical ranks from domain to genus, and each rank-level summary used only nodes carrying that exact rank.

Vertebrate lineages were assigned by searching the full lineage of each chordate for Hyperoartia (lampreys; taxid 117569), Myxini (hagfish; 7762), Chondrichthyes (sharks and rays; 7777), Actinopteri (ray-finned fish; 186623), Amphibia (8292), Lepidosauria (lizards and snakes; 8504), Testudines (turtles; 8459), Crocodylia (1294634), Aves (birds; 8782), Monotremata (9255), Metatheria (marsupials; 9263) and Eutheria (placental mammals; 9347). Lampreys and hagfish form the jawless vertebrates, and the remaining lineages the jawed vertebrates.

Twenty-four species names also appeared as viral RefSeq records filed under the name of their host (for example, *Bos taurus*). For these, each species-level analysis kept the record with the most analyzed codons, which in every case was the host genome. Pooled estimates for viruses were not changed.

### Clade-level tests

Because related species share much of their codon usage^61^, key results were repeated with each genus, family or order counted once, taking the median per-species log odds ratio within each clade (**Fig. 2c**; **Supplementary Figs. 2f and 10b**). The share of clades with a positive or negative median was compared with one-half by an exact two-sided binomial test. To measure how strongly the ramp follows taxonomy, the per-species log odds ratios were winsorized at the 0.5th and 99.5th percentiles, and the share of their variance explained by clade membership (*R*^2^) was calculated at each rank. Each value was compared with 1,000 permutations of species values across fixed clades, with the permutation p-value computed as (1+*b*)/(1+*m*), where *b* is the number of permutations at least as large as observed and *m* = 1,000^62^ (**Supplementary Fig. 10a**).

### Figures

Figure **2**. In **Fig. 2a**, each 10-codon window over the first and last 100 codons is compared with the gene middle, counting forward from the start codon and backward from the stop codon. **Figure 2b** shows the pooled odds ratio and 95% confidence interval for the 5′ ramp in each group over the distribution of per-species estimates, with filled circles marking robust results. **Figure 2c** shows the share of species with a positive ramp and, separately, the share of NCBI families whose median was positive. For **Figs. 2d,e** and **Supplementary Fig. 3**, birds were separated from other non-mammalian vertebrates, and placental mammals, marsupials and monotremes were shown separately; mammals not placed in any of these lineages were excluded. **Figure 2d** shows each species’ slope *k_s_* with the percentage of species with *k_s_* < 0. **Figure 2e** shows each species’ 5′ ramp after third-base matching, with open circles marking the median before matching, filled circles the median after, and percentages giving the share of species with a matched odds ratio above 1. Odds ratios reported in the text for these clades are medians of per-species estimates.

**Figure 3**. **Figures 3a, 3c and 3d** show per-species odds ratios (up to 250 species per group), with bars marking medians, percentages giving the share of species with an odds ratio above 1, and groups without a robust pooled effect drawn in grey. **Figure 3b** shows the pooled odds ratio for each group with no controls, with third-base matching, and with third-base matching plus exclusion of gene ends.

Figure **4**. **Figure 4a** is a circular cladogram of every cellular species with a fully controlled structure-start estimate. Its topology is the NCBI taxonomy at the seven canonical ranks, so it is a classification rather than an inferred phylogeny and branch lengths carry no meaning. To keep small groups visible, each species was given an angle proportional to 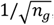, where *n_g_* is the number of species in its organism group, so that each group occupies an arc proportional to the square root of its size. Each species carries a radial bar for its log odds ratio at structure starts, drawn on a square-root scale and capped at odds ratios of 1.08 and 1/1.08, with outward red bars for enrichment and inward blue bars for depletion. **Supplementary Figure 2a** uses the same layout for the 5′ ramp without third-base matching, capped at the 98th percentile of absolute values across cellular species (odds ratio 2.07), with the blue half of the color scale saturating at an odds ratio of 0.9 so that small depletions remain visible. **Figure 4b** shows each vertebrate order with at least four species, together with the jawless orders, in evolutionary order.

**Figure 5**. For each group and pattern, color shows the median per-species odds ratio and circle size the share of species agreeing with the direction of the effect. Groups without a robust pooled effect are drawn as small grey circles. All estimates are fully controlled, except that the 5′ ramp is matched for the third base only. For the coil pattern, the helix versus coil and strand versus coil estimates were inverted, so that values above 1 mean rare codons are enriched in coils.

**Supplementary figures.** The ramp was repeated within each protein length class (**Supplementary Fig. 1a,b**), and each tenth of the gene was compared with the sixth (**Supplementary Fig. 1c**). **Supplementary Figures 2b–e** show birds and mammals by order (orders with at least four species shown individually), all vertebrate lineages, and the 77 classes with at least 15 species. For **Supplementary Fig. 4**, each sense codon other than Met and Trp was tested for use in the 5′ ramp rather than the interior against the other codons for the same amino acid, stratified by species and requiring at least 50 codons at each level. Codons were grouped as A/T-ending, G/C-ending without a CpG dinucleotide, or G/C-ending with a CpG. Associations in **Supplementary Figs. 3c and 6d,e** are Spearman correlations.

### Compute environment

All work ran on a SLURM-managed cluster. Secondary structure prediction used 24 NVIDIA L40S GPUs (48 GB each) across six nodes with four GPUs per node. Each GPU ran as an independent single-GPU process with 8 CPU cores and a 48-hour wall limit. Each process handled its own share of the dataset and wrote its own output shard, so any failed shard could be regenerated by resubmitting it. Work was divided by the actual number of sequences rather than by file chunks, so every GPU received a comparable load. Dataset assembly and all statistical analyses ran on CPU nodes with 32 cores and 1 TB of memory, using 64 parallel worker processes.

### Software

Analyses were run in Python 3.12.2. S4PRED was run under PyTorch^63^ 2.7.1 with CUDA 12.6. Data handling used PyArrow 21.0.0, pandas 2.2.3 and NumPy^64^ 1.26.1; statistical tests used SciPy^65^ 1.15.1; FASTA parsing and genetic code tables used Biopython^66^ 1.81; and figures were made with Matplotlib^67^ 3.10.7 and seaborn^68^ 0.13.2. All random draws used fixed seeds, so every figure and statistic can be reproduced exactly.

### AI Usage

Microsoft Copilot was used to assist with drafting the manuscript and with code development. All content was reviewed, edited, and validated by the authors.

## Code Availability

Code used to build the dataset, analyze it, and produce figures is available on our github: https://github.com/Boehringer-Ingelheim/rare-codon-placement.

## Data Availability

Analyzed data is available on our GitHub: https://github.com/Boehringer-Ingelheim/rare-codon-placement. The raw dataset of coding sequences alongside their predicted protein secondary structure is available for download on our Hugging Face: https://huggingface.co/datasets/jheuschkel/rare-codon-placement.

## Acknowledgements

We thank Boehringer Ingelheim for providing the high-performance computing resources utilized in this work. J.H. gratefully acknowledges funding support from S.C. through his institute professor’s endowed chair, as well as additional support from Boehringer Ingelheim. J.H. thanks Riddhesh Patil for his push for the study of rare codon usage and its link to protein structure.

