## Supplementary Information for "Rare codons frame a translational rhythm at gene starts and between protein structural elements"

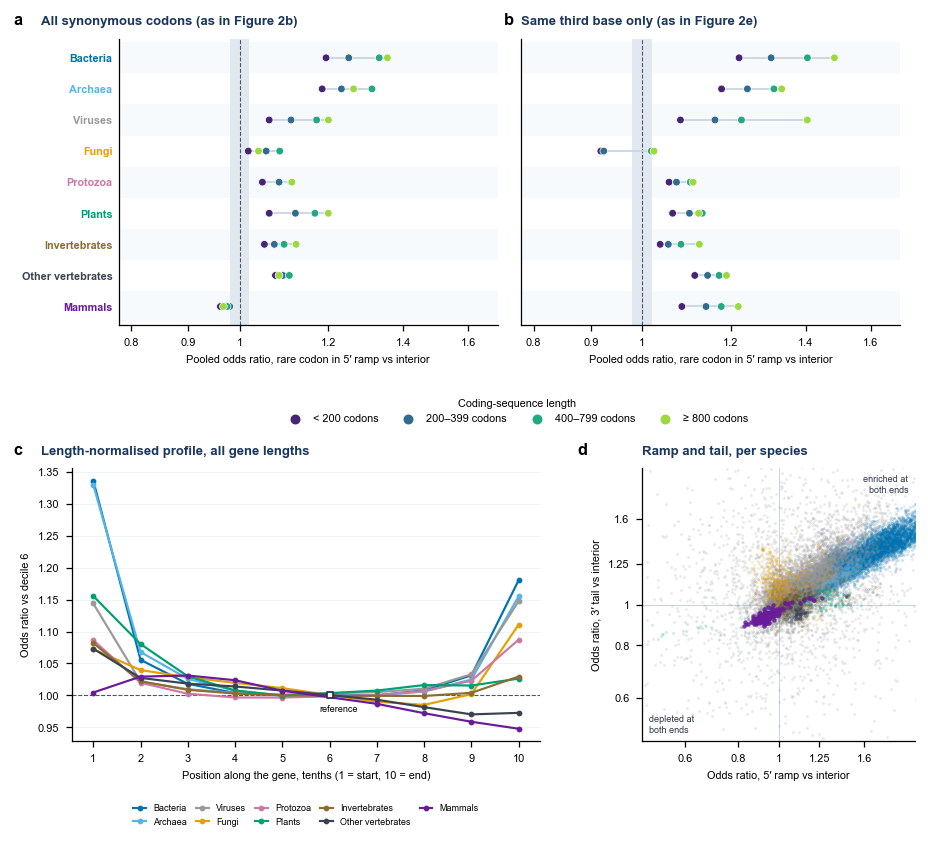

**Supplementary Fig. 1: The 5′ ramp is present in genes of every length and is concentrated at the very start of the gene.** (a) Pooled ramp OR in four gene-length bins, with rare codons compared with all synonymous codons. Outside mammals the ramp is present in every bin and usually strengthens with gene length (bacteria, 1.19 to 1.36), whereas mammals remain below 1 (0.96–0.98). (b) As in (a), with the third base matched. Every group except fungi is enriched in every bin, including mammals (1.09–1.22). (c) Rare-codon OR in each tenth of the gene relative to the sixth. Enrichment peaks in the first tenth in every group except mammals. (d) Ramp OR against 3′ tail OR for each species. Mammals (purple) appear depleted at both ends, but the 5′ depletion arises from third-base composition (Fig. 2d,e).

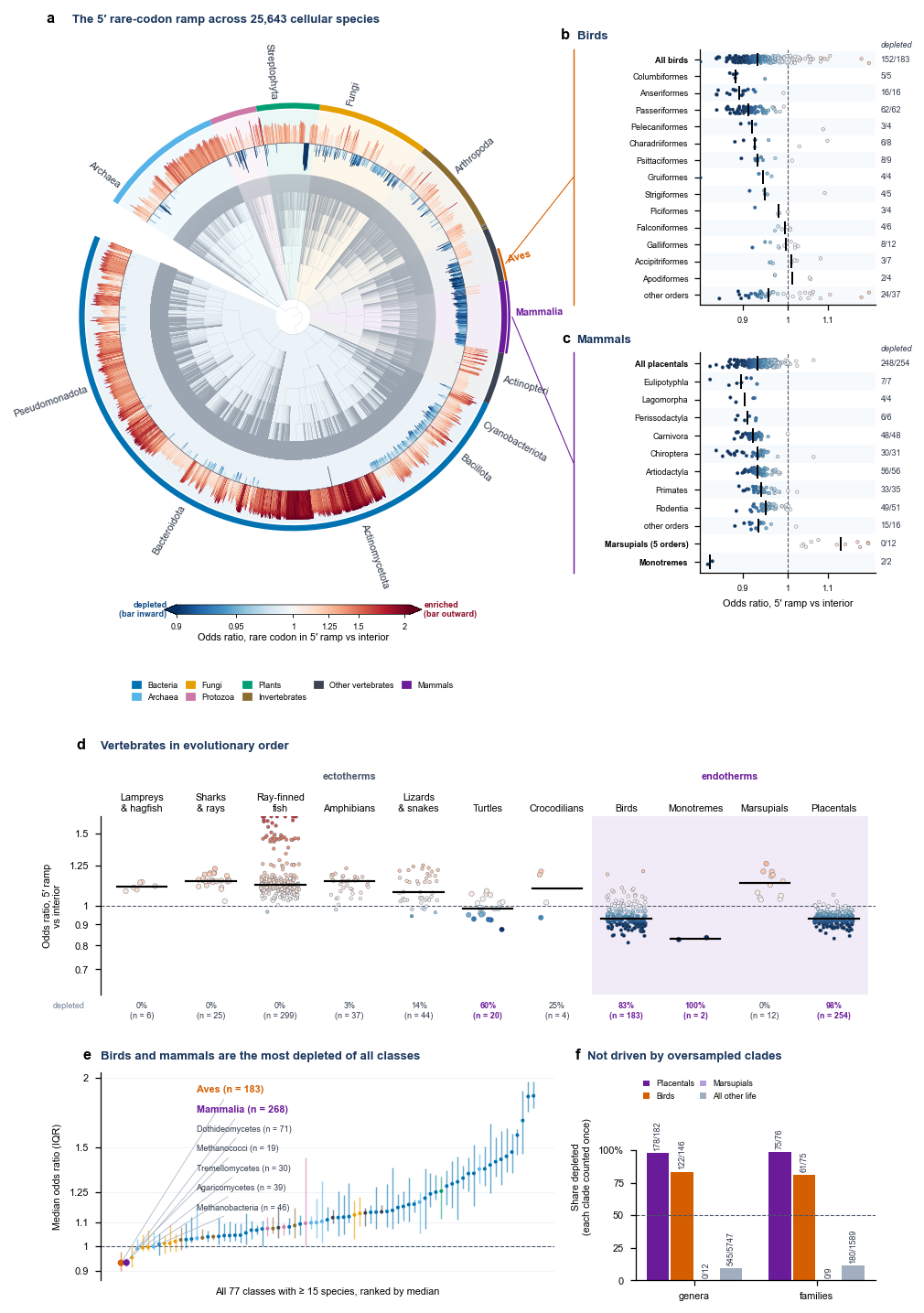

**Supplementary Fig. 2: Without third-base matching, the 5′ ramp appears reversed in birds, placental mammals and monotremes.** Rare codons are compared with all synonymous codons, as in Fig. 2b. (a) All 25,643 cellular species arranged by NCBI taxonomy, one bar per species; outward red bars indicate enrichment in the 5′ ramp and inward blue bars depletion. Mammals (purple bracket) and birds (vermilion bracket) are the only large depleted sections. The color scale is capped at OR 0.9 on the depleted side, below which only 0.6% of species fall. (b) Birds by order. Depletion is widespread (152 of 183 species), including all 62 passerines. (c) Mammals by lineage and order. Every placental order with at least four species has a median OR below 1 and both monotremes are depleted, but none of the 12 marsupials is. (d) Vertebrate lineages in evolutionary order, with the share of species depleted: 0–3% in fish and amphibians, against 83% of birds, 2 of 2 monotremes and 98% of placentals. (e) Median OR and interquartile range for the 77 classes with at least 15 species, ranked by median; birds and mammals are the two most depleted. (f) Each genus and family counted once. In total, 178 of 182 placental genera and 122 of 146 bird genera are depleted, against 9% of genera across the rest of cellular life.

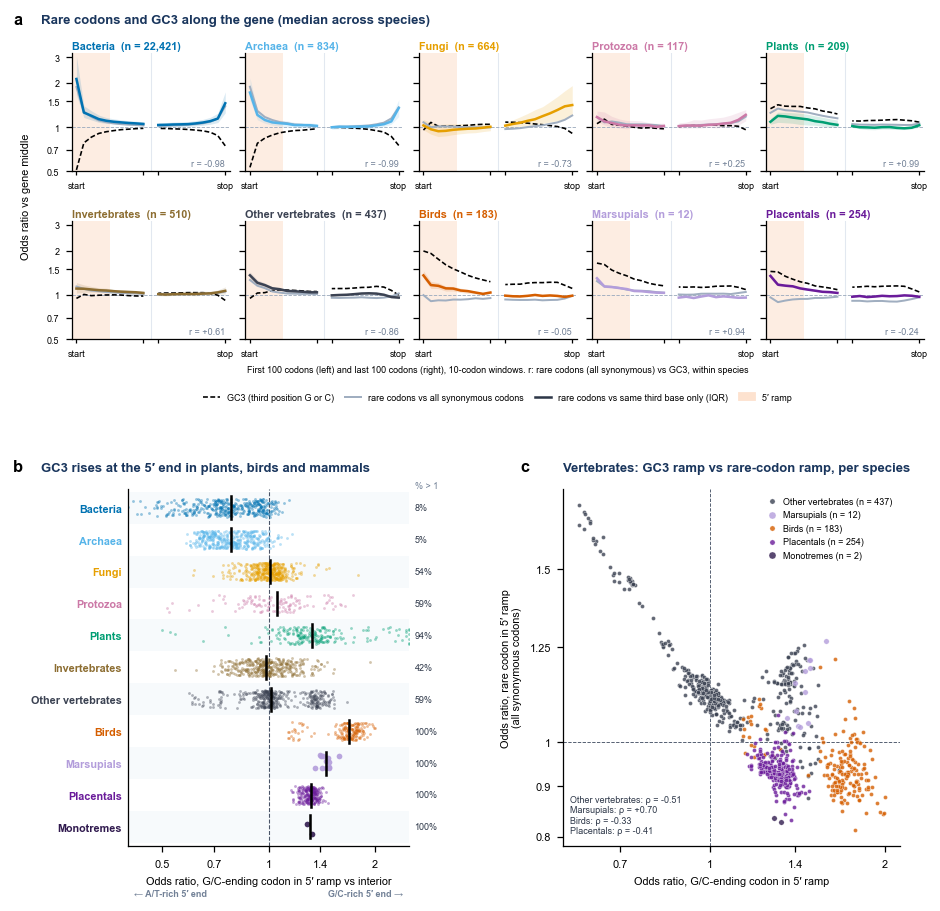

**Supplementary Fig. 3: The GC3 gradient along the gene shapes the ramp when rare codons are compared with all synonymous codons.** (a) Median profiles over the first and last 100 codons relative to the gene middle: GC3 (dashed), rare codons against all synonymous codons (grey) and rare codons against codons sharing their third base (colored, with interquartile range). r is the median within-species correlation between the grey and dashed lines. The grey line mirrors GC3 when rare codons are mostly A/T-ending (bacteria, r = −0.98) and follows it when they are mostly G/C-ending (plants, r = 0.99). (b) GC3 ramp OR for each species. GC3 falls at the start of genes in bacteria and archaea (0.78) and rises in plants (1.33), birds (1.69) and placentals (1.32). (c) GC3 ramp OR against rare-codon ramp OR in vertebrates. A steeper 5′ GC3 rise goes with stronger apparent depletion of rare codons in birds (ρ = −0.33), placentals (ρ = −0.41) and other vertebrates (ρ = −0.51), and with stronger enrichment in marsupials, whose rare codons are mostly G/C-ending (ρ = +0.70).

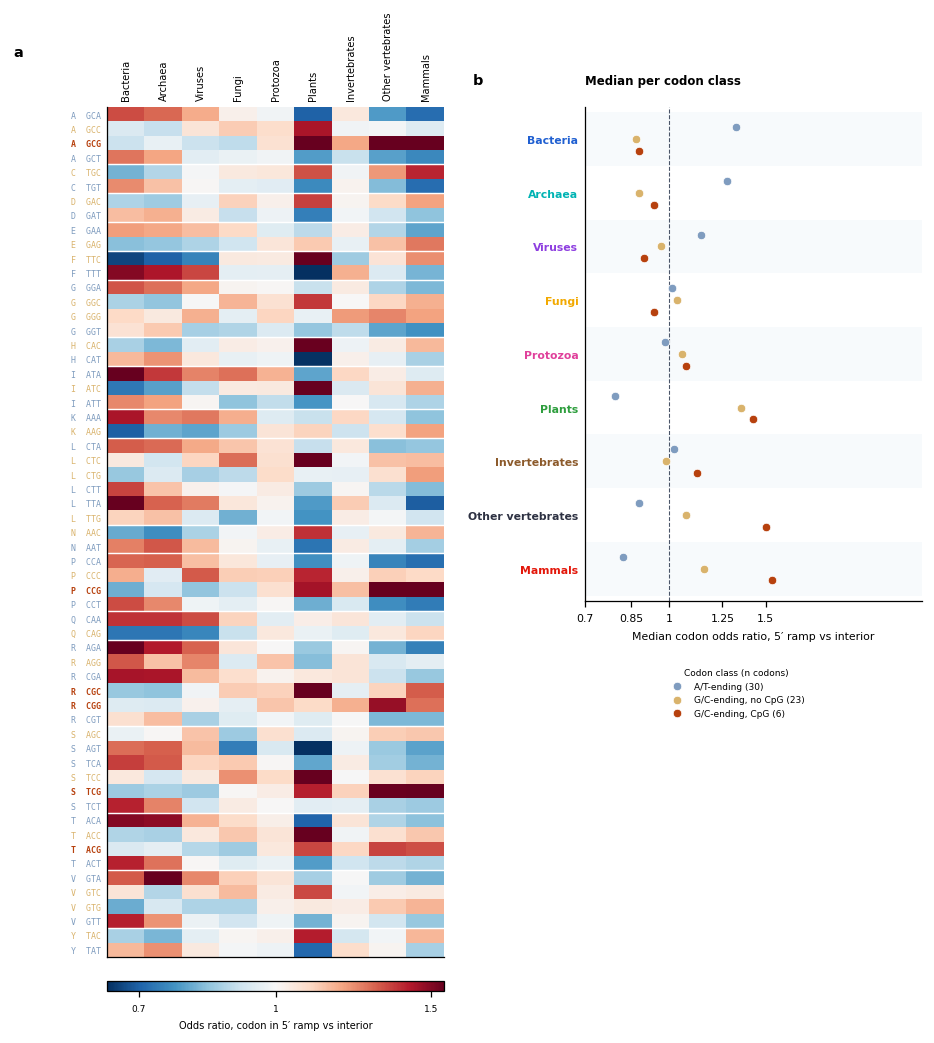

**Supplementary Fig. 4: In vertebrates, CpG-containing codons are the most enriched at the start of genes.** (a) OR for each sense codon in the 5′ ramp versus the gene interior, against the other synonymous codons, in each group. Label color shows codon class: A/T-ending (blue), G/C-ending without CpG (gold) and G/C-ending with CpG (bold rust). (b) Median OR by codon class. CpG codons are the most enriched in mammals (1.54; GCG, 2.57) and other vertebrates (1.50), whereas A/T-ending codons are the most enriched in bacteria (1.33) and archaea (1.27).

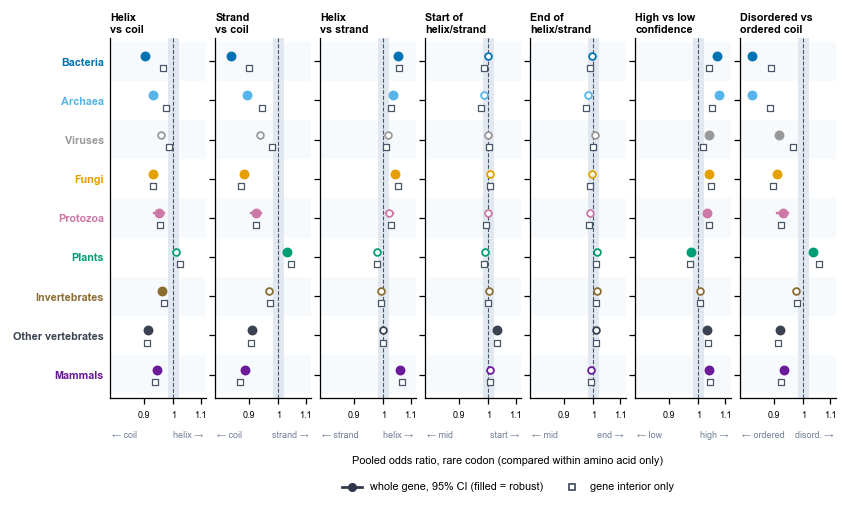

**Supplementary Fig. 5: Without third-base matching, rare codons appear to prefer coil and to avoid low-confidence coil.** Pooled OR for each structural contrast, with rare codons compared with all synonymous codons. Circles show the whole gene (95% CI; filled circles are robust) and squares the gene interior only. Rare codons are less common in helices (0.90–0.96) and strands (0.85–0.97) than in coil in every group except plants, more common where the structure prediction is confident (1.03–1.08), and less common in low-confidence, likely disordered coil (0.83–0.93). Excluding gene ends weakens the bacterial coil preference (helix vs coil, 0.91 to 0.96), and matching the third base removes the rest (Fig. 3b).

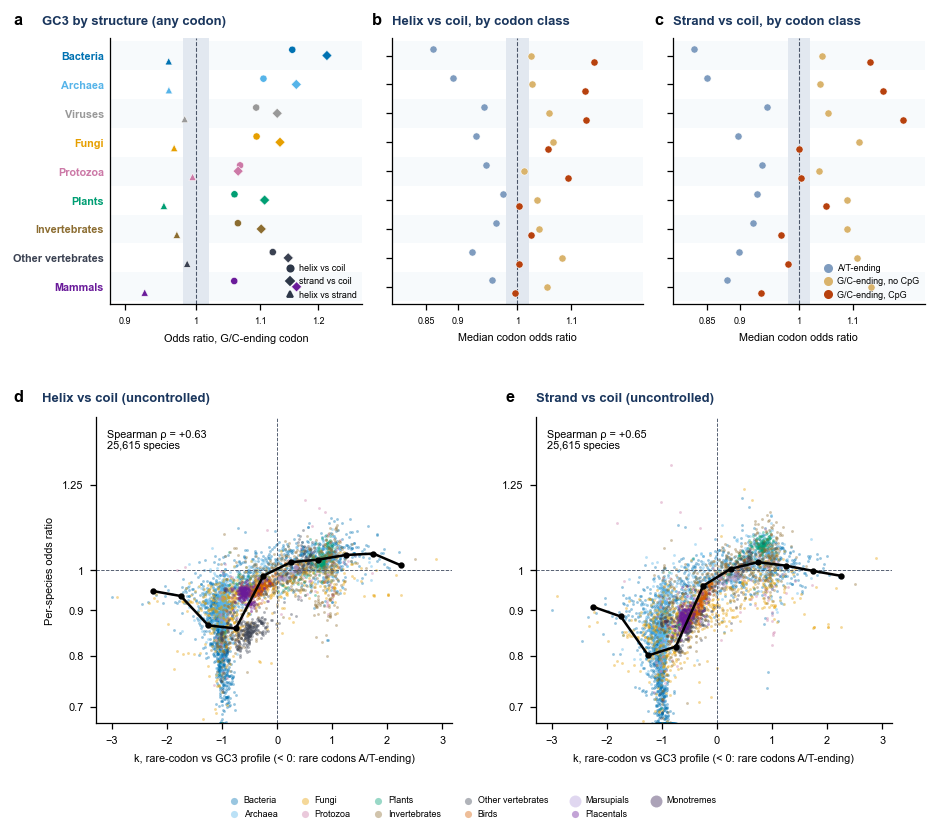

**Supplementary Fig. 6: Helices, strands and coil differ in third-base composition, so uncontrolled structure effects depend on how each species’ rare codons end.** (a) OR for any G/C-ending codon, rare or not, in helix vs coil (circles), strand vs coil (diamonds) and helix vs strand (triangles). Helices (1.06–1.15) and strands (1.07–1.22) contain more G/C-ending codons than coil in every group. (b,c) Median codon-level OR by codon class. A/T-ending codons are less common in helices and strands, whereas G/C-ending codons without CpG are more common. (d,e) Uncontrolled helix vs coil (d) and strand vs coil (e) OR for 25,615 species, plotted against the slope k from Fig. 2d (negative when a species’ rare codons are mostly A/T-ending). Black lines show binned medians. The structure effect closely follows k (Spearman ρ = 0.63 and 0.65).

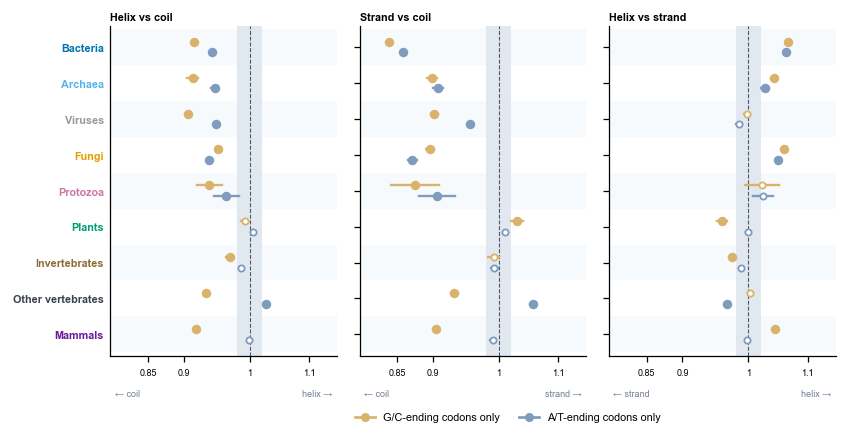

**Supplementary Fig. 7: Over the whole gene, the coil preference holds within both third-base classes in prokaryotes, fungi and protozoa, but in mammals it comes from G/C-ending codons.** Gene ends are not excluded here. Pooled OR within G/C-ending (gold) and A/T-ending (blue) codons over the whole gene (95% CI; filled markers are robust). In bacteria, archaea, viruses, fungi and protozoa, rare codons avoid helices (0.91–0.96) and strands (0.84–0.96) within both classes. In mammals the effect comes from G/C-ending codons (helix vs coil 0.92, against 1.00 for A/T-ending codons). In other vertebrates, A/T-ending codons show the opposite pattern (helix vs coil 1.03; strand vs coil 1.06).

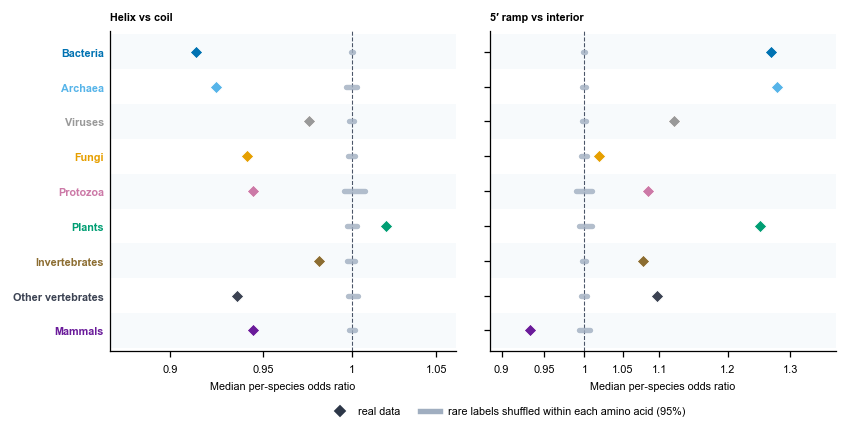

**Supplementary Fig. 8: Permuting rare-codon labels removes structural and ramp effects.** Median per-species OR for helix vs coil and for the 5′ ramp in the observed data (diamonds) and across 20 replicates in which rare-codon labels were permuted among synonymous codons within each species and amino acid (grey bars, 95% range). All permuted medians fall between 0.99 and 1.01, whereas observed medians reach 0.91 for helix vs coil and 1.28 for the ramp.

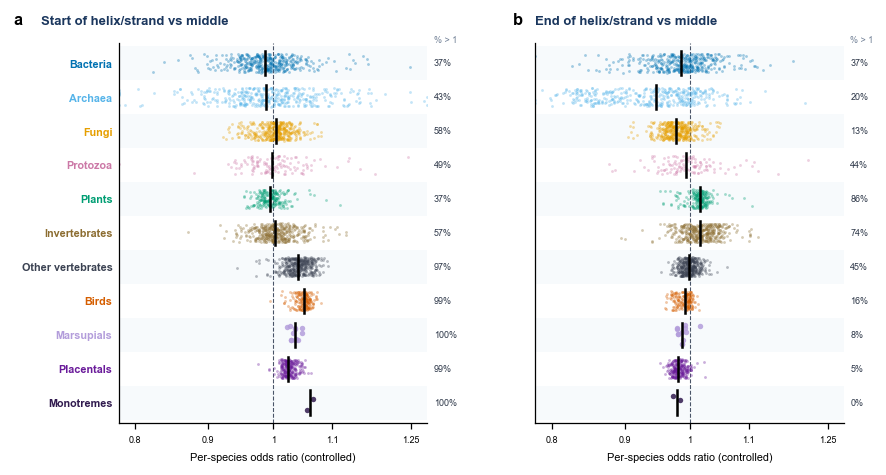

**Supplementary Fig. 9: Rare codons mark the starts of helices and strands in every jawed vertebrate clade, whereas depletion at element ends is weaker and less consistent.** OR for a rare codon in the first (a) or last (b) three residues of a helix or strand against its middle, by clade, with all controls applied (up to 400 species per clade; bars mark medians and numbers give the share of species with OR above 1). (a) Element starts are enriched in other vertebrates (1.04; 97% of species), birds (1.05; 99%), marsupials (1.04; 12 of 12), placentals (1.03; 99%) and monotremes (1.06; 2 of 2); all other groups lie close to 1 (37–58%). (b) Element ends are depleted in birds (16% of species above 1), marsupials (8%), placentals (5%), archaea (20%) and fungi (13%), but not in other vertebrates (45%), and are enriched in plants (86%) and invertebrates (74%).

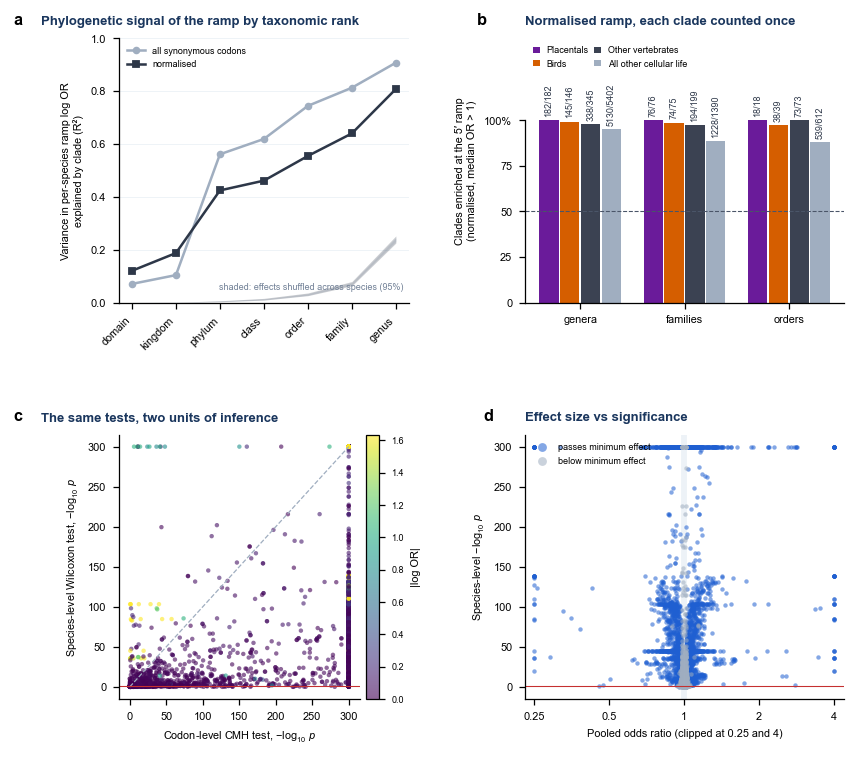

**Supplementary Fig. 10: The ramp is strongly inherited, holds across independent clades and should be tested across species rather than codons.** (a) Share of variance in per-species ramp estimates explained by clade at each taxonomic rank, before (grey) and after (black) third-base matching; the shaded band shows the range expected by chance across 1,000 permutations. The share rises from 0.56 at phylum to 0.91 at genus before matching and from 0.42 to 0.81 after (P < 0.001 at every rank). (b) Share of clades with a median ramp OR above 1 after matching, counting each genus, family or order once: 182 of 182 placental genera, 145 of 146 bird genera and 95% of genera across the rest of cellular life (sign tests, all P < 0.001). (c) Codon-level Cochran–Mantel–Haenszel P values against the species-level Wilcoxon P values used throughout, for 3,216 tests. The codon-level test gives the smaller P value in 84% of tests and reaches P < 10⁻¹⁰ in 146 tests that are not significant at the species level. (d) Effect size against significance. In total, 724 tests are significant despite a negligible effect, which is why a robust result also requires |log OR| ≥ 0.02 and agreement from more than 60% of species.
